# Case report: Presumed intensive foraging bouts in blue sharks

**DOI:** 10.64898/2026.12.29.777412

**Authors:** Kyosuke Seki, Norie Tokunaga, Soma Tokunaga, Shian-Jhong Lin, Wei-Chuan Chiang, Yuuki Y. Watanabe

**Affiliations:** Research Center for Integrative Evolutionary Science, The Graduate University for Advanced Studies, SOKENDAI, Hayama, Kanagawa, Japan; Integrative Evolutionary Science, Graduate Institute for Advanced Studies, The Graduate University for Advanced Studies, SOKENDAI, Hayama, Kanagawa, Japan; Department of Evolutionary Studies of Biosystems, The Graduate University for Advanced Studies, SOKENDAI, Hayama, Kanagawa, Japan (Current: Hawai‘i Institute of Marine Biology, University of Hawai‘i at Mānoa, Kāne‘ohe, HI, USA); Eastern Fishery Research Center, Fisheries Research Institute, Ministry of Agriculture, Chenggong, Taitung, Taiwan

**Keywords:** Biologging, Foraging behavior, Pop-up satellite archival tag, Case report

## Abstract

**Background:** Recording in-situ foraging behavior using biologging tags is challenging in pelagic fishes mainly because feeding events occur only occasionally unlike marine endotherms. Recent advances in pop-up satellite archival tags (PSATs) have enabled recording fine-scale fish behavior, including accelerations, for extended periods, if tags are physically recovered. Blue sharks *Prionace glauca* have been studied using PSATs, but their foraging strategies remain unresolved because most previous studies relied on coarse-scale, satellite-transmitted movement data.

**Results:** We recorded fine-scale behavior for 6.4 and 150.6 days in the two sharks tagged in Taiwan and Japan, respectively. During some dives, both individuals exhibited repeated ascents and descents with magnitudes of less than 10 m, with mean depth gradually increasing or decreasing over the periods. Their pitch fluctuated widely, sometimes exceeding the range from -50 to +50 deg. Burst swimming up to 3 m s^-1^ in speed also occurred repeatedly. We identified ten such events, with the longest event lasting over 2 h. These observations suggest that the sharks may have encountered prey aggregations, such as forage fish and squids, and repeatedly attempted to capture prey while moving vertically. Exploiting such prey aggregations may be more important than hunting solitary prey in this opportunistic feeder.

**Conclusions:** Despite limited sample size, this study reports putative, intensive feeding behaviors in open oceans, highlighting the importance of PSAT recovery for better understanding the foraging strategies of pelagic fishes.

## Backgrounds

Successful hunting is fundamental to survival and reproduction in predatory animals. In marine environments, prey are often heterogeneously distributed in space and time[1]. Understanding how marine predators locate and exploit such prey aggregations is an important challenge in marine ecology.

Recent advances in biologging technology have enabled researchers to record in-situ foraging behavior in various marine predators[2]. For example, animal-borne cameras have revealed hunting strategies of Weddell seals beneath Antarctic sea ice[3]. Hunting behavior and success of chick-rearing Adélie penguins were recorded for the entire foraging trips by linking acceleration data with animal-borne cameras[4]. However, recording foraging events remains challenging in pelagic fishes, such as sharks. In these ectothermic or regionally endothermic animals, feeding events occur only occasionally[5], largely because their metabolic rates and energy requirements are much lower than those of endotherms (birds and mammals). Previous studies that attached animal-borne cameras on sharks have recorded few or no feeding events during the limited recording periods (a few hours)[6–8]. As a different approach, several studies have inferred prey ingestion based on changes in visceral or stomach temperature in regionally endothermic fishes[9–11]. However, this approach cannot be applied to ectothermic species.

Pop-up satellite archival tags (PSATs) have become major tools for studying horizontal movements and diving behaviors of pelagic fishes over months[12–14]. Recent models have acceleration sensors, a key parameter to examine body movement and kinematics in free-ranging animals[4,15]. PSATs detach automatically after a predetermined period and transmit summarized data via satellite. However, those data have limited temporal resolution (e.g., 5–10 min intervals for depth and temperature), making it difficult to identify behaviors associated with foraging. Only if PSATs are physically recovered do they provide long-term, high-resolution behavioral data.

Blue sharks *Prionace glauca* are widely distributed in tropical and temperate waters and among the most extensively studied pelagic sharks using PSATs[16–19]. They repeatedly dive to the mesopelagic zone and occasionally exceed 1,000 m[20]. A previous study used a biologging package, including a video camera, to show that blue sharks exhibited burst swimming events indicative of foraging at depths of 5–293 m during the one-day records[21]. However, long-term records from recovered PSATs may reveal additional patterns of foraging behavior that are difficult to detect during short-term observations. In this study, we report high-resolution archival data obtained from two recovered PSATs attached to blue sharks.

## Methods

### Fieldwork and instrumentation

Fieldwork was conducted off Taitung (23° 02′ N, 121°28′E), in southeastern Taiwan, in July 2024, and in Suruga Bay (34° 49′ N, 138°22′E), in Shizuoka Prefecture, Japan, in December 2024 (Figure 1). Sharks were captured using longlines. For each shark, total length (TL) was measured, and body mass was estimated from TL[22]. A PSAT (MiniPAT, Wildlife Computers, Redmond WA, USA) attached to a tether was secured to the base of the first dorsal fin using a titanium anchor mounted on an applicator. The tags recorded depth, ambient water temperature, light level and tri-axial acceleration at 3 s intervals. Among four tags deployed, two were physically recovered. A tag deployed off Taiwan detached approximately 6.4 days after release and was recovered off Iriomote Island, Japan. Prior to tag release, the shark descended to a depth of approximately 1,900 m, near the programmed depth threshold of automatic release. During this descent, depth increased steadily and tri-axial acceleration showed little variation, suggesting that the shark had died and was sinking. This period was excluded from the analysis. A tag deployed in Suruga Bay detached approximately six months after release and was subsequently recovered in the same bay.

**Figure 1.**
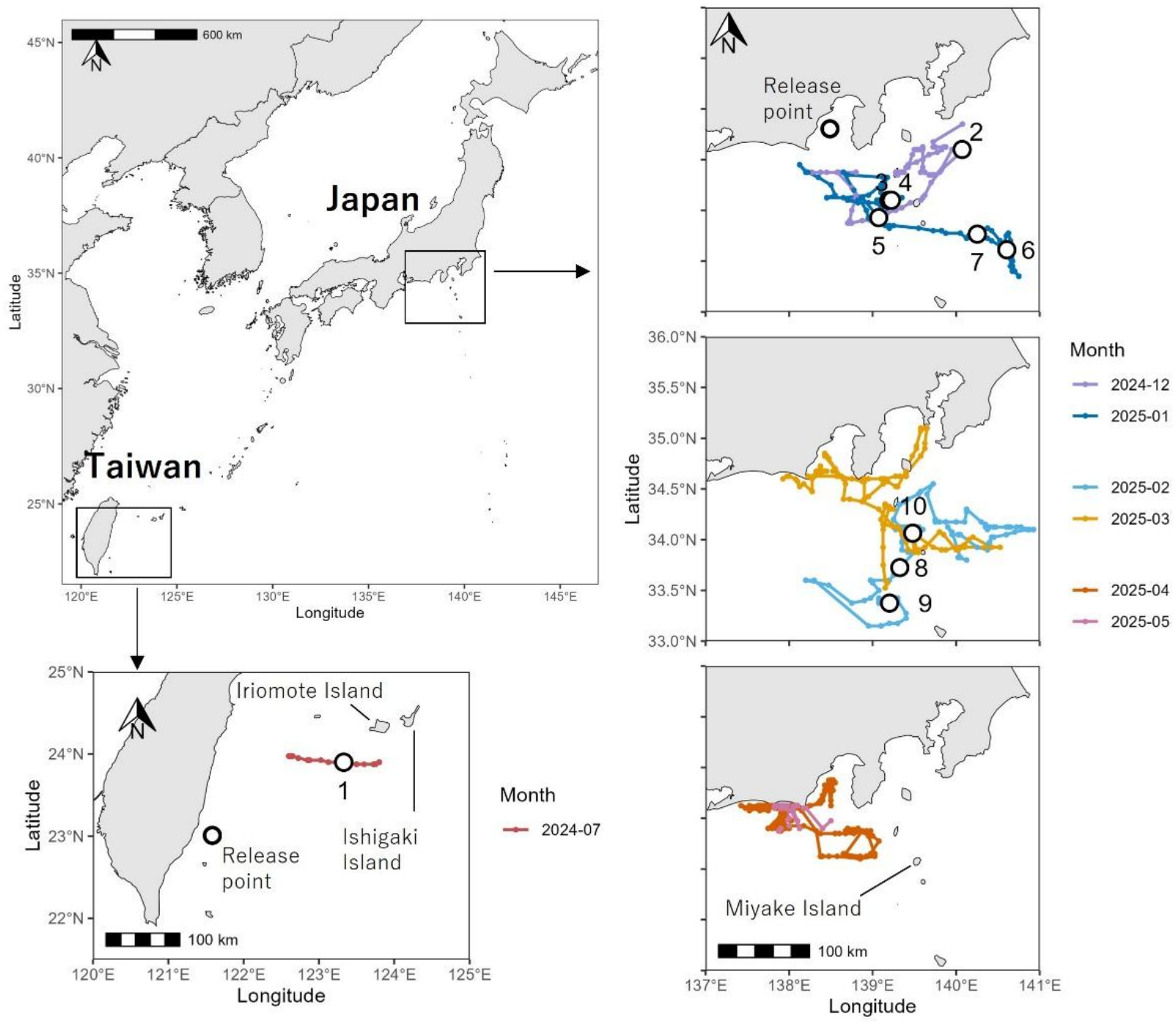
Tracking data and locations of the ten events. The movement track of the shark tagged off Taiwan is shown below the overview map of Japan and Taiwan, whereas that of the shark tagged in Suruga Bay is shown to the right. Tracking data are color-coded by month. The shark tagged off Taiwan moved offshore toward the waters around Iriomote and Ishigaki Islands, and Event No. 1 occurred during this movement. The shark tagged in Suruga Bay also moved offshore and subsequently swam around several islands, including Miyake Island. Events occurred between December and early March, whereas no events were recorded from late March to May.

### Tag data analysis

Daily shark locations were estimated using Wildlife Computers’ GPE3 geolocation model, which incorporates light-level, temperature, and depth data as environmental constraints. Because acceleration was recorded at 3-s intervals, rapid body movements could not be resolved, and static and dynamic acceleration could not be separated. The recorded acceleration was therefore assumed to primarily reflect the static component, and pitch was estimated from longitudinal acceleration. Assuming that shark pitch angle is zero when the sharks swam near the surface, the offset between the tag and shark pitch was corrected[23]. To assess whether the corrected pitch angles reflected the shark’s vertical movements despite potential tag movement, we examined the relationship between the corrected pitch angles and the rate of depth change. The two variables were negatively correlated in both sharks, with Pearson’s correlation coefficients of −0.54 (n = 191,275) and −0.78 (n = 3,477,050) for the sharks tagged in Taiwan and Japan, respectively. These results suggest that the pitch angles reflected the sharks’ vertical movements. Swimming speed (m s^-1^) was estimated as the absolute rate of depth change divided by the sine of the absolute pitch angle. To minimize estimation errors at low pitch angles, only data with absolute pitch angles exceeding 20 deg were used, following previous studies [24,25]. Additionally, to quantify relative body movement, Vectorial Dynamic Body Acceleration (VeDBA) was estimated from the raw tri-axial acceleration (Ax, Ay, and Az; m s^-2^) using the following equation:

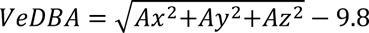

Negative values resulting from the subtraction of gravitational acceleration (9.8 m s^-2^) were set to zero. Acceleration, depth, and temperature data were processed using IGOR Pro ver. 6.37 (WaveMetrics Inc., Lake Oswego, OR, USA) and Ethographer ver. 2.0[26].

## Results

The shark tagged in Taiwan moved toward Ishigaki Island, southwestern Japan, during the deployment period (Figure 1; Table 1). The shark tagged in Suruga Bay, Japan, moved into offshore waters (Figure 1; Table 1). From late December 2024 to early March 2025, the shark moved around Izu Islands, before returning to coastal waters between late March and May 2025.

**Table 1:** Summary of the two blue sharks from which PSATs were recovered and the resulting archival records.

| **Shark ID** | **Tagging Site** | **Tagging date** | **Pop-up date** | **Recording duration (days)** | **TL (cm)** | **Estimated body mass (kg)** | **Sex** | **Maximum Depth (m)** | **Number of events** |
|---|---|---|---|---|---|---|---|---|---|
| **Shark 1** | Off Taitung, Taiwan | 2024/7/19 | 2024/7/25 | 6.4 | 197 | 48.7 | Female | 665 | 1 |
| **Shark 2** | Suruga Bay, Japan | 2024/12/9 | 2025/5/8 | 150.6 | 270 | 130.7 | Male | 740 | 9 |

Both sharks repeatedly dived to 300–400 m, reaching maximum depths of 665 and 740 m, respectively (Table 1; Figure 2). During most dives, pitch angles remained at relatively constant positive and negative values during ascent or descent, as reported in previous studies of sharks[27,28]. During some dives, however, the sharks repeatedly made fine-scale ascents and descents, with mean depth gradually increasing or decreasing. Pitch angles fluctuated widely between positive (i.e., upward) and negative values (i.e., downward), sometimes exceeding +50 deg or falling below −50 deg. The magnitude of depth fluctuations was less than 10 m in most cases (Figure 3b). Burst swimming up to 3.07 m s^-1^ was also observed during these periods (Table 2). We identified a total of ten events characterized by fine-scale ascents and descents, with burst swimming: one in the shark tagged in Taiwan and nine in the shark tagged in Japan (Figure 1; Table 2; Additional file: Figure S1). The sharks ascended overall during three events and descended during the remaining seven. During the events, mean VeDBA ranged from 0.20 to 0.69 m s^-2^. To quantify changes in pitch during these events, the mean rate of absolute pitch change was calculated as the cumulative absolute changes divided by event duration. These rates ranged from 149.6 to 416.8 deg min^-1^ (Table 2), and their mean was significantly higher than that during other ascent and descent periods recorded from two sharks (Welch’s two-sample t-test, *P* < 0.01, n=10 and 7,448, respectively). During these events, burst swimming events were detected based on a threshold of 0.58 m s^-1^ (i.e., the doubled mean swim speed for both individuals). Burst swimming was detected 2–252 times per event. The mean peak speeds during burst swimming ranged from 0.67 to 1.32 m s^-1^ among events, while maximum swimming speeds ranged from 0.70 to 3.07 m s^-1^ (Figure 3b; Table 2).

**Figure 2.**
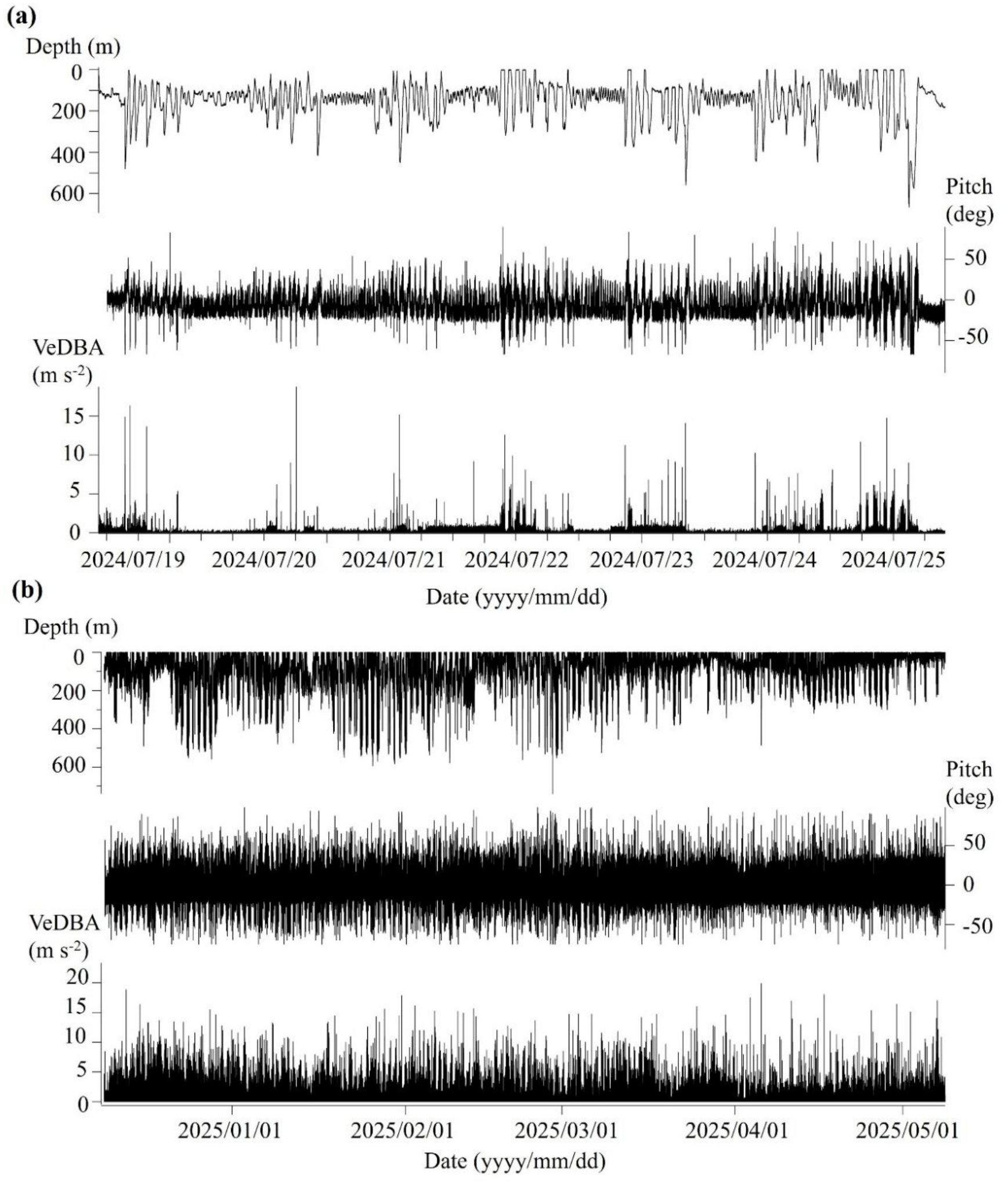
Overall time-series profiles of depth (m), pitch (degrees), and VeDBA (m s^-2^) for the shark tagged off Taiwan (a) and the shark tagged off Japan (b).

**Figure 3.**
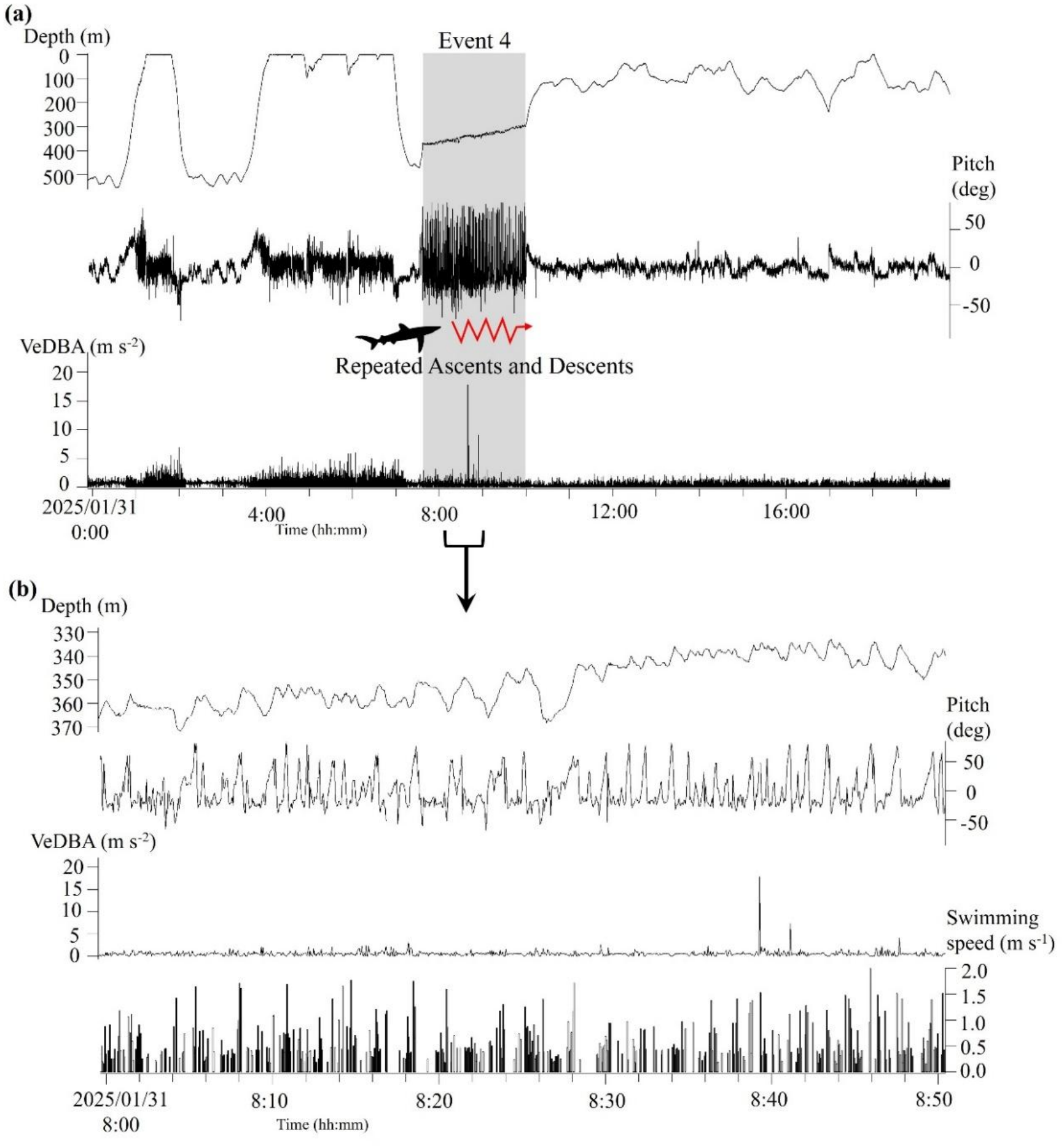
(a) : Time-series profiles of depth, pitch angle, and VeDBA (m s^-2^) before, during, and after Event No. 4 recorded from the shark tagged in Japan. The gray area indicates the event period. During the event, pitch angle changed frequently over a short period, indicating repeated fine-scale ascents and descents. (b) : Expanded view of Event No. 4 showing depth, pitch angle, VeDBA (m s^-2^), and estimated swimming speed. Swimming speed was calculated only when the pitch angle exceeded 20 deg, resulting in intermittent gaps in the time series. Burst swimming at approximately 1–2 m s^-1^ was occasionally observed during the event.

**Table 2:** Characteristics of the ten events observed in two blue sharks.

|  | **Event No.** |  |  |  |  |  |  |  |  |  |
| **Parameter** | **1** | **2** | **3** | **4** | **5** | **6** | **7** | **8** | **9** | **10** |
|---|---|---|---|---|---|---|---|---|---|---|
| **Event start time<br>(yyyy/mm/dd hh:mm:ss)** | 2024/7/25 3:23:04 | 2024/12/21 5:23:13 | 2025/01/06 9:12:01 | 2025/01/11 21:35:28 | 2025/01/16 11:49:31 | 2025/01/23 15:12:01 | 2025/01/31 7:37:10 | 2025/02/20 3:00:10 | 2025/02/26 23:52:40 | 2025/03/9 1:29:19 |
| **Duration (min)** | 5.60 | 10.05 | 17.60 | 27.80 | 19.90 | 9.30 | 142.25 | 77.95 | 91.25 | 38.80 |
| **Mean Temp (℃)** | 13.2 | 13.7 | 20.0 | 16.8 | 19.4 | 20.4 | 16.7 | 18.2 | 16.3 | 13.6 |
| **Ascent/Descent** | Descent | Descent | Descent | Descent | Descent | Ascent | Ascent | Descent | Ascent | Descent |
| **Depth range (m)** | 449.0–464.5 | 129.5–320.5 | 30.0–105.0 | 41.50–473.50 | 23.0–93.0 | 167.0–154.0 | 376.0–291.0 | 7.0–236.5 | 362.5–277.5 | 321.5–354.0 |
| **Mean VeDBA (m/s<sup>-2</sup>)** | 0.29 | 0.69 | 0.67 | 0.54 | 0.22 | 0.39 | 0.49 | 0.20 | 0.39 | 0.49 |
| **Mean rate of absolute pitch change (deg min<sup>-1</sup>)** | 393.2 | 324.5 | 146.9 | 300.2 | 296.4 | 416.8 | 225.6 | 238.3 | 225.6 | 268.8 |
| **Number of burst swimming** | 2 | 34 | 55 | 101 | 47 | 32 | 252 | 76 | 152 | 72 |
| **Mean peak speeds during burst swimming (m sec<sup>-1</sup>)** | 0.67 | 1.20 | 1.32 | 1.01 | 0.98 | 1.10 | 1.02 | 0.90 | 0.98 | 0.99 |
| **Maximum swimming speeds (m sec<sup>-1</sup>)** | 0.70 | 2.30 | 2.73 | 2.07 | 1.86 | 1.67 | 2.43 | 1.84 | 1.95 | 3.07 |

Events identified from two blue sharks. Event 1 was recorded from the shark tagged off Taiwan, whereas events 2-10 were recorded from the shark tagged off Japan. Depth range is presented according to the direction of movement (shallow to deep for descents; deep to shallow for ascents). The mean rate of absolute pitch change was calculated from the cumulative absolute changes in pitch angle during each event, divided by event duration.

Although the movement characteristics described above were common across events, their duration varied from 5.6 to 142.3 min (Table 2). Depth ranges within events varied from approximately 13.0 to 432.0 m, with longer events not necessarily covering greater depth ranges (Additional file: Figure S2). The starting depths of events varied from 7 to 449 m. Six events occurred at night or in the early morning, whereas the remaining four occurred during the daytime. The time of day showed no clear association with event starting depth, depth range, or direction of depth change (ascent or descent). Mean water temperatures at event onset ranged from 13.2 to 20.4°C.

## Discussion

In this study, we obtained high-resolution behavioral data on blue sharks recorded by PSATs and identified conspicuous events characterized by repeated fine-scale ascents and descents, wide fluctuations in pitch, and bursts of swimming speed. A previous study reported that blue sharks typically swim at approximately 0.5 m s^-1^, whereas swimming speeds of 1–2 m s^-1^ have been observed during attacks on squids[21]. These similarities in swimming speed, together with the repeated changes in pitch and depth, suggest that the events detected in this study are associated with foraging. Some events persisted for more than one hour, during which the sharks gradually ascended or descended (Table 2). The sharks may have encountered prey aggregations and repeatedly attempted to capture prey while moving vertically.

Bathypelagic cephalopods, such as oegopsid squids, pelagic forage fishes, such as myctophids and anchovies, are important prey for blue sharks in the western North Pacific[29,30]. These prey form aggregations, supporting our suggesting that the observed events were associated with hunting of prey aggregations. In the Atlantic, blue sharks have been reported to occupy shallower waters at night and deeper waters during the day; this diel pattern was suggested to reflect the daily vertical movement of prey, including squid[16]. Interestingly, the events were recorded during both day and night and across a wide range of depths (Table 2). This finding is consistent with the view that blue sharks are opportunistic feeders and exploit prey across a wide range of depths[29,31].

Although PSATs have been widely used to study the movement and diving behavior of large fishes, most studies rely on data transmitted via satellite[32]. Previous studies that recovered PSATs from pelagic fishes primarily examined fine-scale depth data [33–36] and few have focused on acceleration data from recovered PSATs[37,38]. The present study illustrates that high-resolution archival data can help characterize intensive feeding bouts that occur only occasionally. Only ten such events were identified from a combined five-month recording period in two sharks, suggesting that these behaviors may be difficult to detect in short-term biologging studies. Although recovery of PSATs from pelagic fishes remains a challenge, this study demonstrates that obtaining archived fine-scale data, including acceleration data, can provide valuable insights into their behavioral ecology.

## Declarations

### Ethics approval and consent to participant

This study was conducted in accordance with the animal experimental protocol approved by the Institutional Animal Care and Use Committee of the Graduate University for Advanced Studies, SOKENDAI and the Animal Care Committee of the Fisheries Research Institute, Taiwan.

### Consent for publication

Not applicable.

### Availability of data and materials

The datasets are available from the corresponding author on reasonable request.

### Authors contributions declaration

N.T. and Y.Y.W designed the experiment. N.T., S.T., S.-J. L., and W.-C. C. performed the fieldwork. K.S. analyzed the data. K.S. wrote the paper with inputs from Y.Y.W., N. T., and S. T.

## Acknowledgments

We thank the captain (H. Hasegawa) and crew of the boat *Chokane-Maru* for help in tagging sharks, the captain (M. Matsushita) of the boat *Taiyo-Maru* for tag recovery. We sincerely thank Captain (J.W. Su) and crew members of the shark longline *FV YI-XING NO.68* for their skill in catching blue sharks.

