## Additional_file for "Case report: Presumed intensive foraging bouts in blue sharks"

### Supplement Figures

Supplementary Figure S1.
Time-series profiles of pitch angle and depth for each behavioral event. Red and black lines represent pitch angle and depth, respectively, and gray area indicates the event period. Note that the time and depth scales differ among events, whereas the pitch-angle scale is fixed from −90 deg to + 90 deg.

Event No. 1

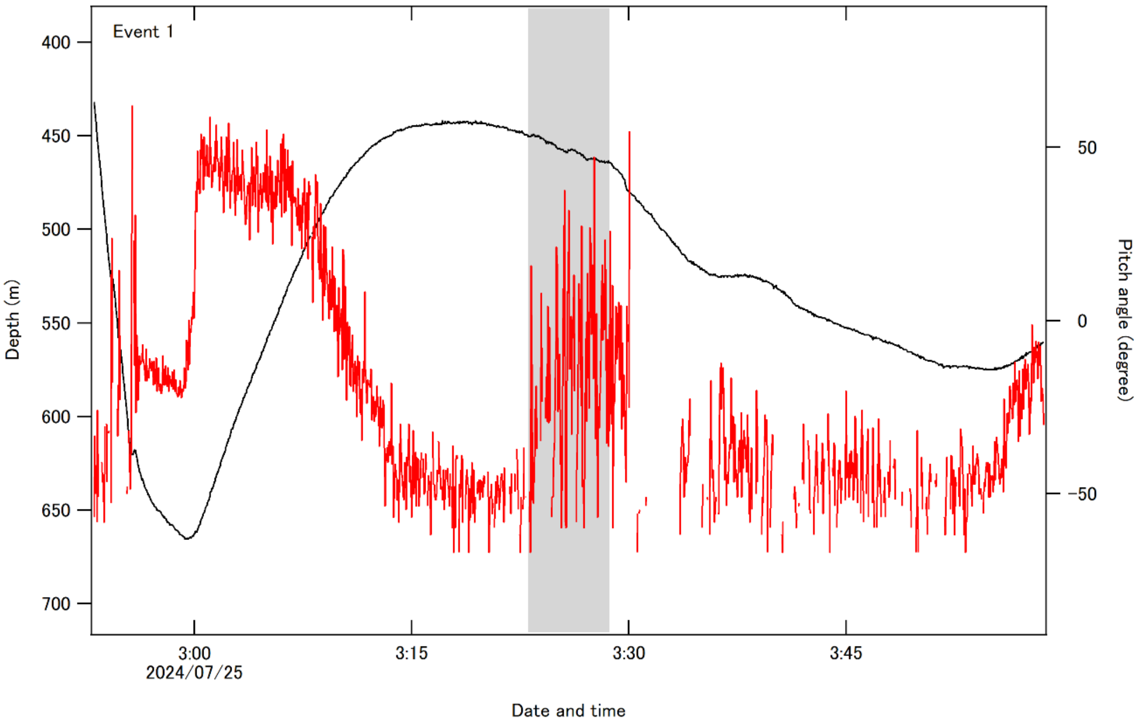

Event No. 2

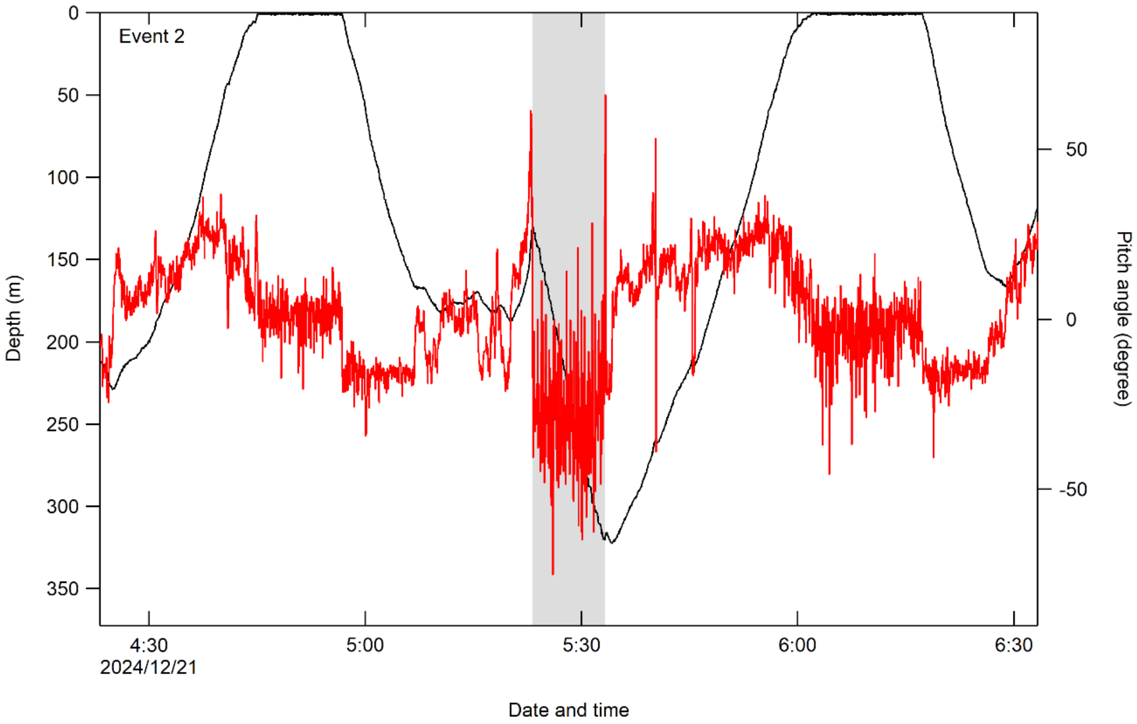


Event No. 3

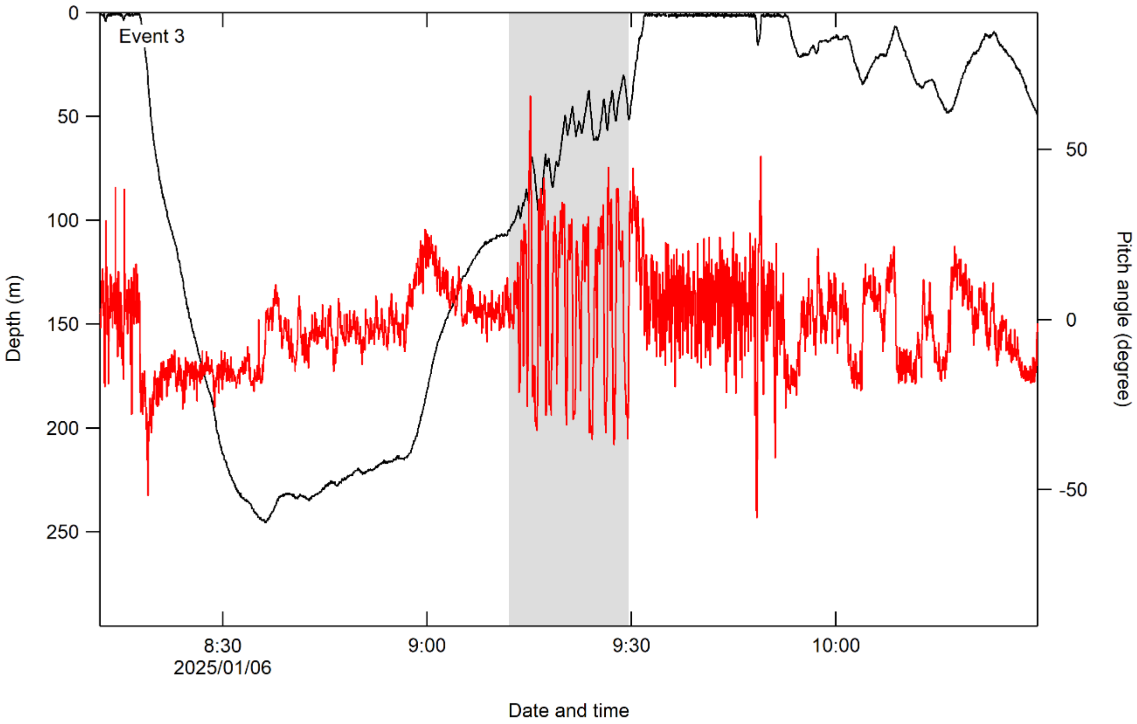

Event No. 4

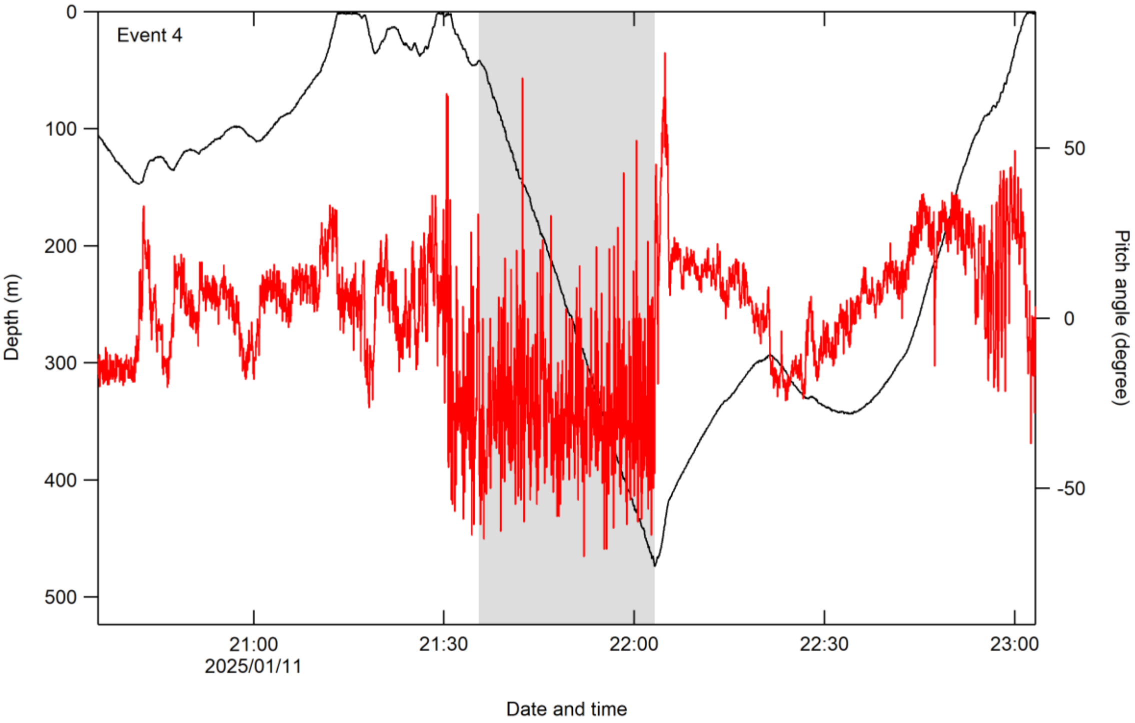



Event No. 5

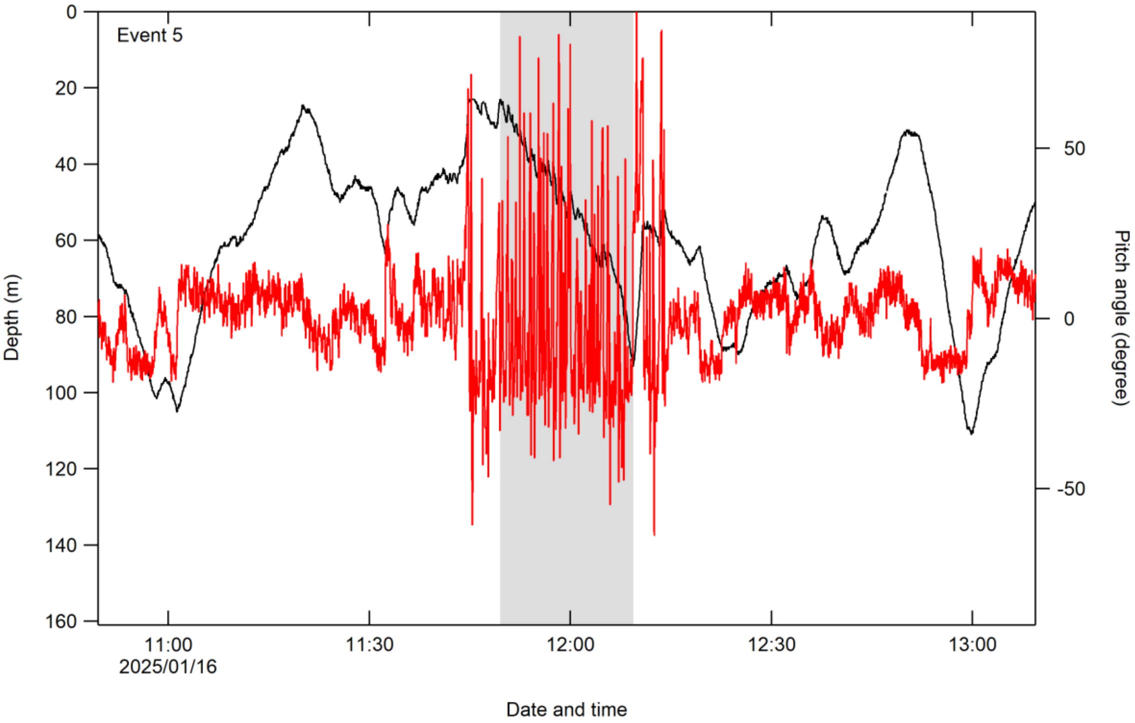

Event No.　6

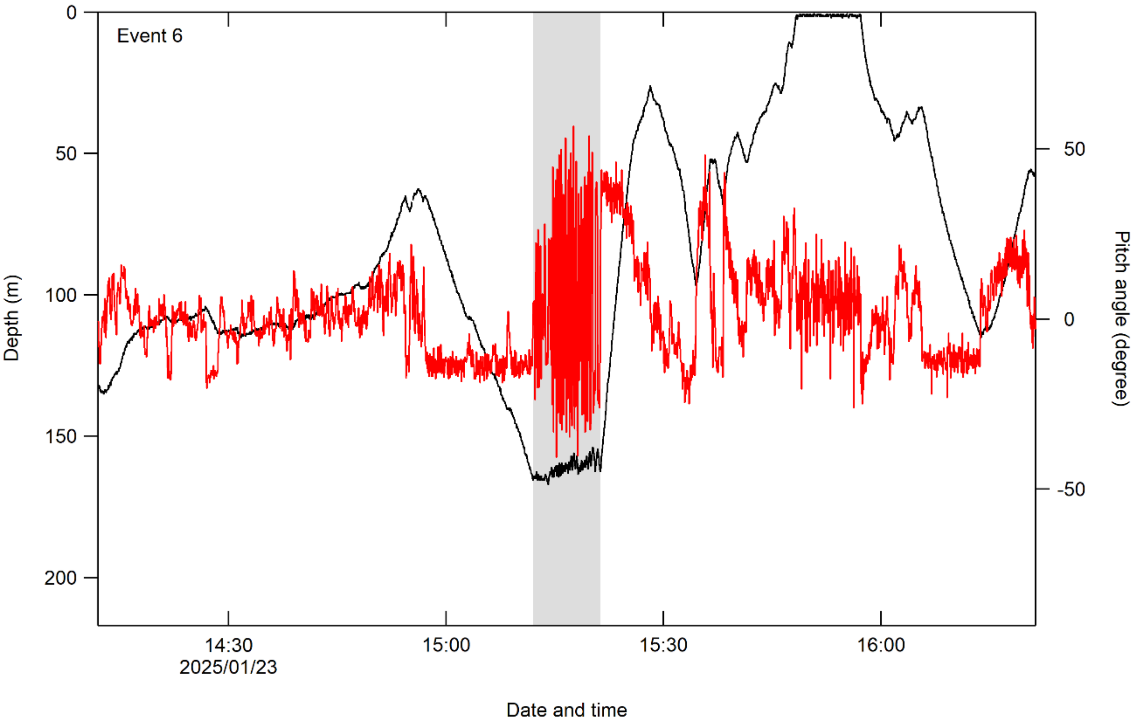


Event No. 7

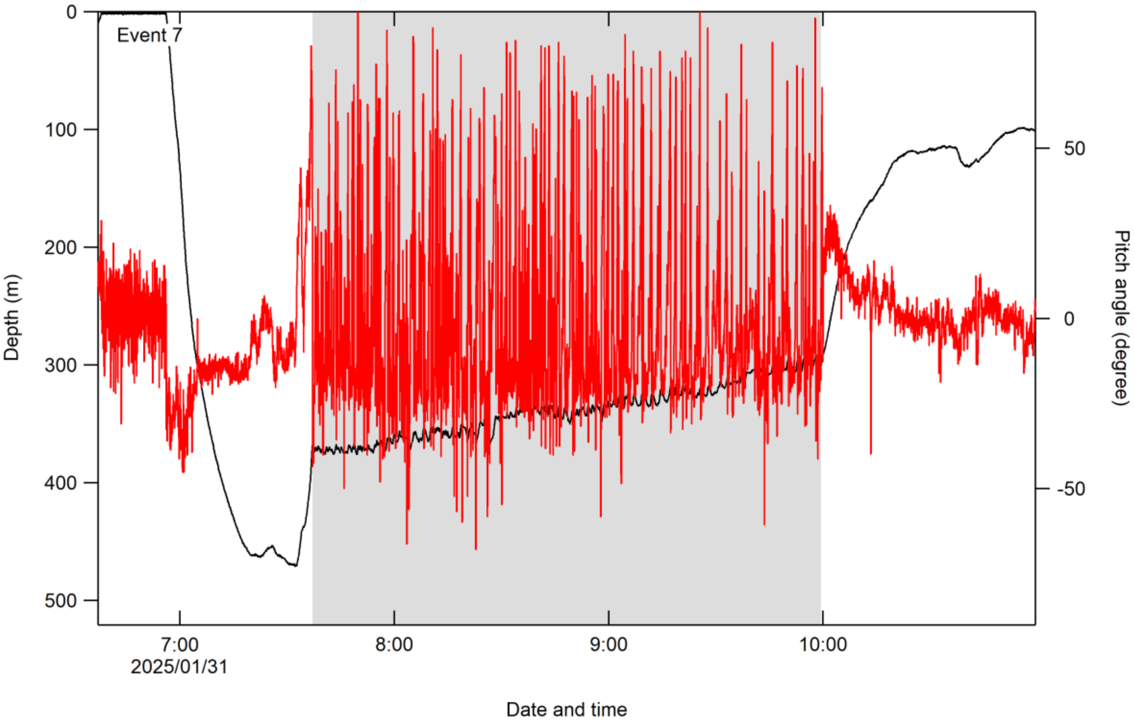

### Event No. 8

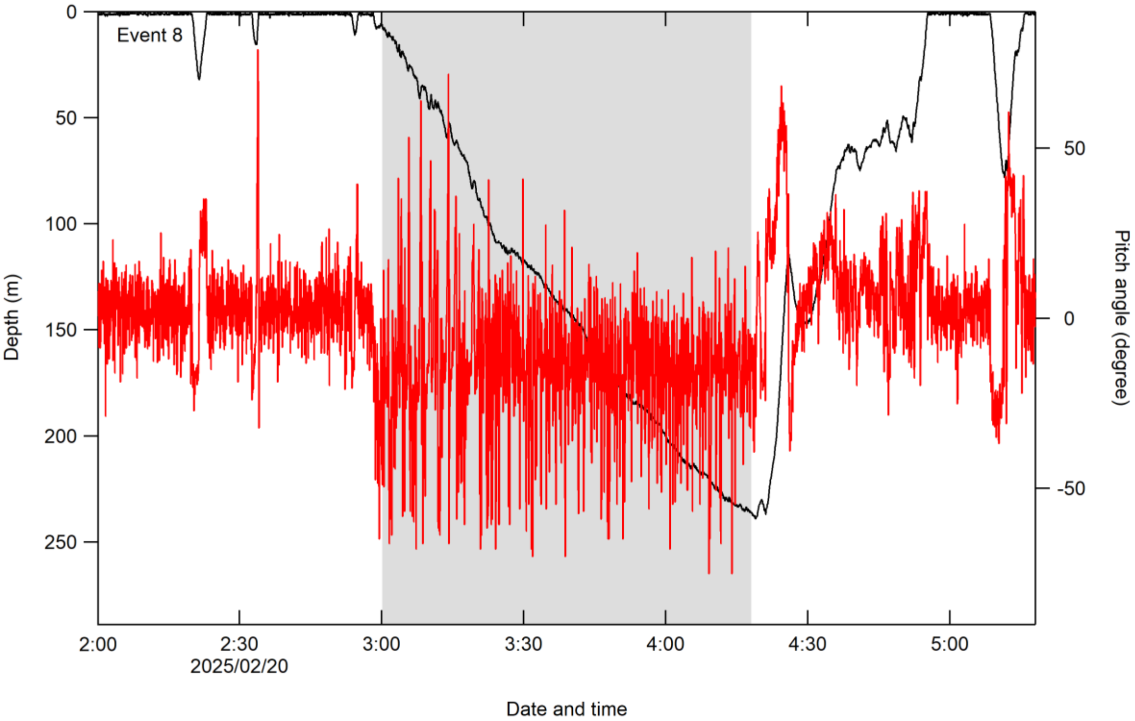


### Event No. 9

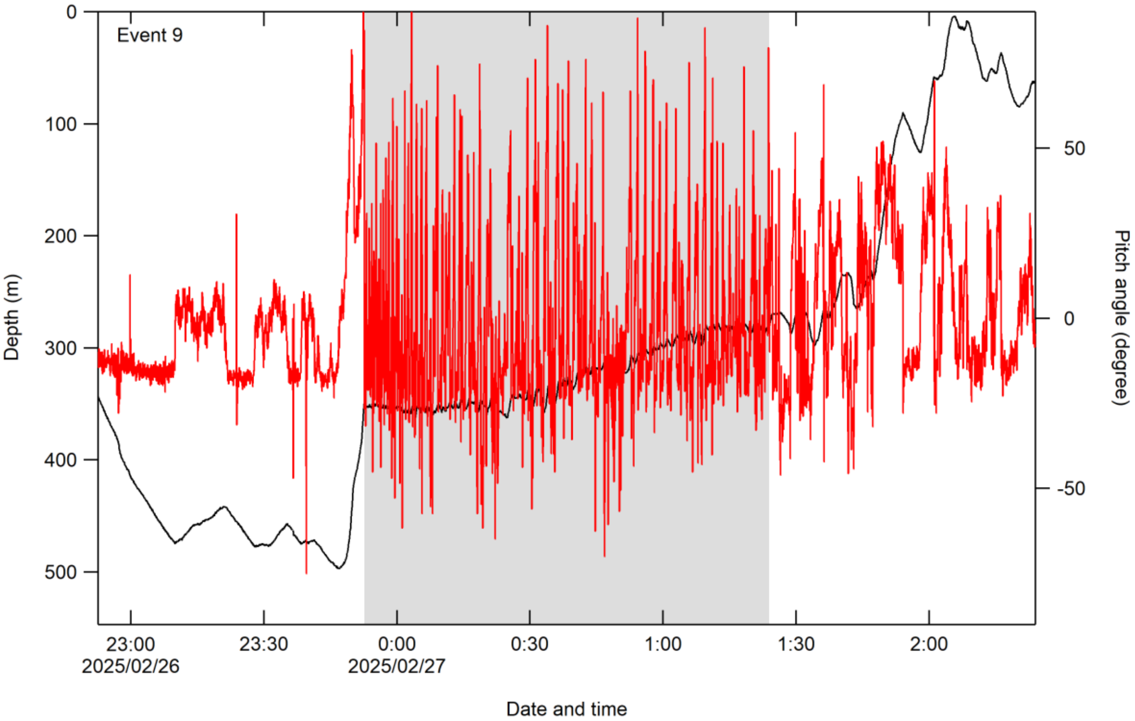

Event No.　10

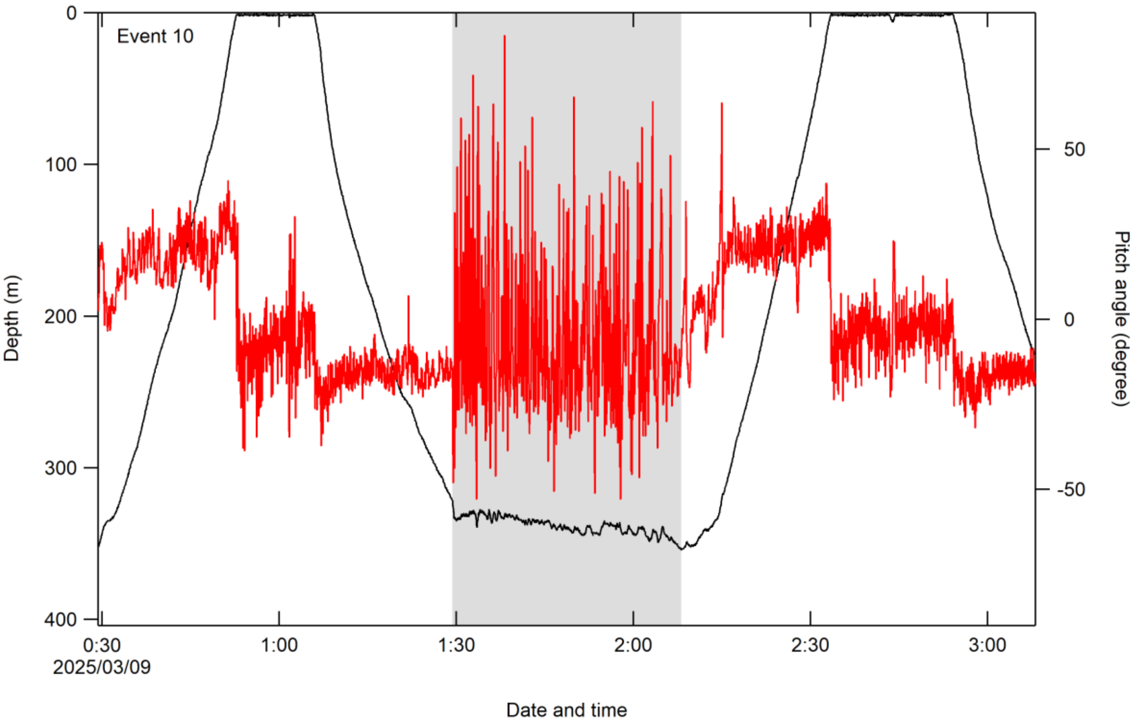

Event 10
Depth (m)
0
100
200
300
400
Pitch angle (degree)
50
0
-50
0:30
2025/03/09
1:00
1:30
2:00
2:30
3:00
Date and time

Supplementary Figure S2.

Relationship between event depth range and duration. represents an event, with color indicating the direction of depth change (red, ascent; blue, descent). Pearson's correlation analysis indicated no significant relationship between depth range and duration ($r = 0.033$, $p = 0.928$).

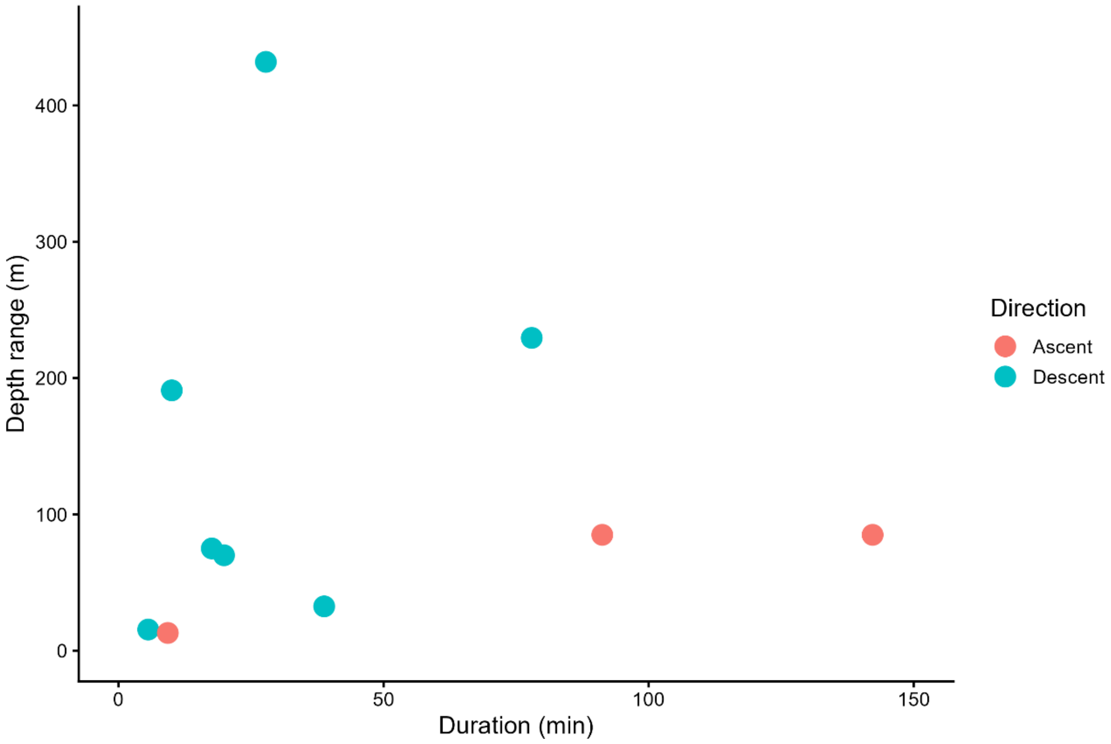
